# Time-Resolved Single-Cell Imaging Reveals Graded Envelope Failure of *Escherichia coli* on *Pantala flavescens* Wing Nanopillars

**DOI:** 10.64898/2026.12.11.773252

**Authors:** Slahuddin, Conrad Mcdonnell, Rob Fagan, Iram Liaqat, Ahmed Zia, Andrew J. Parnell, Ashley Cadby

## Abstract

Nanostructured insect wings kill bacteria on contact, but how an individual cell dies on such a surface is poorly understood. Using time-resolved *in situ* fluorescence imaging, we followed single *Escherichia coli* cells carrying a constitutive GFP label, stained with propidium iodide (PI), on the wing of the dragonfly *Pantala flavescens*. Killing did not occur as instantaneous rupture. Instead, the cell envelope failed in a graded sequence: green fluorescence rose transiently, to approximately 2.5-fold above baseline, before PI entered, then declined as the red PI signal increased, with the full transition taking approximately 15 to 30 minutes per cell. Because GFP expression is constitutive, we interpret the early green rise as a biophysical change in the existing protein pool as the envelope begins to fail, rather than an induced stress response, and PI entry as the later enlargement of envelope defects. SEM, AFM, contact angle goniometry and ATR-FTIR showed a dense array of nanopillars approximately 130 nm tall and spaced on the order of 250 nm, on a strongly hydrophobic cuticle (water contact angle 124°– 142°) whose chemical composition did not differ between wing regions, consistent with a topographic rather than chemical origin for killing. These results resolve an intermediate state preceding lysis and suggest that a synthetic mimic need only reproduce the wing’s surface geometry.

## Introduction

Many antibiotics rely on highly potent, specific interactions to disrupt the cell envelopes of common human pathogens, such as *Escherichia coli* and *Staphylococcus aureus*. While the first early 20th-century antibiotics stemmed from beta-lactams, the ongoing evolution of bacteria allows resilient strains to evade these drugs, survive, and inevitably develop resistance. This has triggered an “evolutionary arms race” between the critical need for antibiotics in human healthcare (kidney dialysis, surgery, wound management) and the innate drive for bacterial survival.

Bacteria excel at developing countermeasures and rapidly disseminating these genetic modifications through horizontal gene transfer (HGT). This mechanism allows them to readily share resistance strategies with neighboring populations, including different strains or even with entirely different species. Given that the development of new antibiotics can take decades, while bacterial resistance evolves rapidly, it is essential to explore alternatives that offer long-term efficacy. Ideally, these alternative strategies would target mechanisms against which bacteria cannot easily evolve, a pursuit often considered the “Holy Grail” of modern microbiology.

Naturally-occurring insect wings possess nanoscale structures that offer distinct functional advantages over conventional antibiotics. In addition to minimizing light reflectance, the well-known “moth-eye” effect (1, 2), these nanostructured biosurfaces have anti-adhesion properties that prevent microbial attachment and, intriguingly, have been shown to actively kill bacterial cells. Optimized through millions of years of evolution, these highly ordered biological blueprints provide excellent starting designs for developing next-generation bactericidal materials (3).

Dragonflies are among several insects that possess wing surfaces covered with dense, chitin biopolymer nanopillar structures. Previous work has demonstrated that these nanostructures physically damage bacterial cells upon contact; intriguingly there is cell deformation and subsequent lysis without the need for chemical agents. The earliest documented demonstration of a biological surface exhibiting this bactericidal property involved nanostructured cicada wings (4). To validate that this mechanism was purely mechanical, researchers coated the wing with a chemically inert, ultra-thin layer of gold. The preservation of the bactericidal effect confirmed that cell death was driven by nanotopography rather than an underlying biochemical factor, such as surface lipids or charged moieties. This contact-based killing mechanism is effective against a broad spectrum of bacteria, including both Gram-positive and Gram-negative species (5), though it typically shows lower efficacy against Gram-positive bacteria due to their thick, protective peptidoglycan layer.

The bactericidal efficiency of these natural nanostructures depends strictly on topographic parameters such as pillar height, spacing, density, and surface stiffness (6, 7). However, a comprehensive systematic study is still required to determine the optimal nanofeature dimensions, which likely vary depending on the bacterial form factor, e.g. cocci or rod-shaped bacilli. When bacteria settle on these surfaces, it is reported that the resulting mechanical stress exceeds the tensile strength of the bacterial cell envelope, inducing lysis (8). Crucially, there is currently no evidence that bacteria can develop resistance to a purely physical killing mechanism, positioning this approach as a viable, long-term alternative to conventional chemical antibiotics. Inspired by dragonfly wings, several studies have successfully replicated such nanopatterns on synthetic materials using various metals and polymers (6). These biomimetic surfaces demonstrate robust, long-lasting antibacterial performance, highlighting their potential for medical devices and high-frequency touch hygienic surfaces (door handles) in clinical settings (9).

Despite this progress, how an individual bacterium dies on a nanostructured surface remains unresolved. Most mechanistic evidence comes from electron microscopy of fixed cells (4, 8, 10) or from population-level viability assays at set time points, which record the end state of a cell but not the order or timing of the events that lead to it. Whether killing is an abrupt rupture or a progressive failure of the envelope therefore cannot be determined from these data alone.

Here we follow that process directly. We image individual *E. coli* cells *in situ* on the native wing of the dragonfly *Pantala flavescens*, using a constitutive GFP label and propidium iodide to track envelope integrity over time. We combine this with characterisation of the wing surface by SEM, AFM, contact angle goniometry and ATR-FTIR, to relate the sequence of cell death to the topography and chemistry the cells encounter, and to inform the design of synthetic mimics.

## Methods

### Specimen collection

Dragonfly specimens were collected from Daska, a sub-district in the Sialkot District of Punjab, Pakistan (32.32°N, 74.35°E; elevation 242 m above sea level). This location is situated between major irrigation pathways, including the Bambanwala-Ravi-Bedian (BRB) and Marala-Ravi-Link (MRL) canals; this extensive freshwater network and its associated microclimate support highly diverse Odonata populations.

Adult *Pantala flavescens* specimens were sampled using lightweight aerial insect nets (diameter ~45 cm) during peak activity hours (9:00 to 18:00) in August 2025 under clear, sunny weather conditions. Sampling strategies and field preservation followed protocols established by Zia (11) and Chaudhry (12).

Species identification was confirmed using the diagnostic taxonomic keys of Fraser (13) and Chaudhry (12), evaluating key morphological features such as wing venation, body coloration, and abdominal markings. The wings were then carefully excised from the thorax using fine forceps, air-dried at room temperature, and stored individually in labelled wax envelopes to prevent damage prior to structural and biochemical analyses.

### Wing nanostructure characterization

The surface wettability of *P. flavescens* wings was evaluated by measuring the static water contact angle using a contact angle goniometer (Ossila, Sheffield, UK). Prior to analysis, the wing surfaces were gently cleaned with a stream of dry nitrogen gas to remove loosely adhered dust and contaminants without altering the native nanotopography or surface chemistry. Forewings and hindwings were mounted flat onto glass microscope slides using double-sided adhesive tape.

High-purity deionized water (Purelab Flex, ELGA; resistivity 18 MΩ cm) was used as the probe liquid. To establish a baseline reference, contact angle measurements were conducted on clean, untreated glass slides to serve as control surfaces. A fixed droplet volume of 4 *µ*L was dispensed onto the upper (dorsal) surface of the wings using a 10 *µ*L microsyringe (Hamilton, USA). Static contact angles were calculated from stable, immobile droplets utilizing the goniometer’s integrated camera and analysis software. Measurements were primarily focused on the central regions of both forewings and hindwings; however, to evaluate potential spatial variations across larger wing areas, independent measurements were also recorded across the basal, middle, and apical zones.

### Scanning electron microscopy

Wing surface morphology was characterised at the micro- and nanoscale by SEM using a JSM-6010LA microscope (JEOL Ltd., Japan) with InTouchScope software. Untreated wings were air-dried at room temperature, sectioned into appropriately sized fragments, mounted onto angled SEM stubs using double-sided conductive carbon discs (AGG3357N, Agar Scientific Ltd.), and sputter-coated with a 10 nm gold layer (Agar Scientific Ltd.) to prevent charging. Gold-coated samples were used for SEM only; all quantitative feature measurements (height and spacing) were obtained from uncoated wings by AFM.

### Atomic force microscopy

The three-dimensional nanotopography and local mechanical variation of *P. flavescens* wings were resolved by AFM using a Digital Instruments Dimension 3100 system. Dry wings were sectioned into small fragments and mounted onto aluminium AFM stubs (Agar Scientific Ltd.). To prevent deformation of the surface nanostructures, sections were immobilised using Reprorubber Thin Pour (Flexbar Machine Corporation, USA), a low-shrinkage crosslinking polysiloxane with negligible volume change on curing.

Topographic and phase imaging were performed in tapping mode using sharp, rectangular silicon cantilevers equipped with monolithic pyramidal tips (Scout 350, NuNano, UK). The probes featured a nominal tip radius of curvature of ~5 nm (guaranteed less than 10 nm) and a resonant frequency of ~350 kHz.

All raw AFM data were processed using Gwyddion, an open-source scanning probe microscopy analysis software. Topographic height matrices were levelled and utilized for spatial profiling, surface roughness calculations, and three-dimensional surface reconstructions. Corresponding phase images were systematically evaluated to qualitatively map mechanical contrast and assess variations in material stiffness across distinct anatomical regions of the wing.

### ATR-FTIR spectroscopy

Chemical composition and regional heterogeneity of the *P. flavescens* wing samples (*n* = 4, denoted w1–w4) were evaluated via Fourier-transform infrared (FTIR) spectroscopy. Spectra were recorded using a PerkinElmer Spectrum 2 spectrometer equipped with a Universal Attenuated Total Reflection (UATR) single-reflection diamond crystal accessory. Prior to sample analysis, an internal background spectrum of the clean diamond crystal was acquired for baseline correction.

The wing specimens were placed directly onto the crystal, and a reproducible force of ~110 N was applied to ensure uniform, high-quality contact. FTIR spectra were collected in absorbance mode over a wavenumber range of 450– 4000 cm^−1^ at a spectral resolution of 4 cm^−1^, averaging 4 scans per spectrum. To assess potential chemical variations across the wing topography, independent measurements were systematically performed across distinct anatomical zones, including the middle, distal, and edge regions. Data interpretation focused on identifying key diagnostic absorption bands corresponding to characteristic organic functional groups.

### Bacterial culture preparation

*Escherichia coli* strain MG1655-GFP, a GFP-labelled version of the well-characterized clonal group K-12, was used throughout this study (kindly provided by Dr Eleanor Harrison, University of Sheffield, UK). Frozen glycerol stocks were streaked onto Lysogeny Broth (LB) agar plates and incubated overnight at 37 °C to yield isolated colonies. Plates containing well-defined single colonies were stored at 4 °C short-term.

To prepare the experimental cultures, an isolated colony was inoculated into 5 mL of sterile LB broth and incubated overnight at 37 °C with shaking. In the morning, the stationary-phase culture was subcultured at a 1:20 dilution into fresh LB broth and incubated under the same conditions until mid-exponential growth phase, defined by an optical density (OD_600_) between 0.4 and 0.5 (typically achieved within ~45 min).

Dragonfly wing specimens were carefully affixed to the bottom of individual wells in a 24-well tissue culture plate using the same Reprorubber adhesive as used for AFM, ensuring complete submersion of the dorsal surface during fluidic incubation. Prior to bacterial inoculation, the mounted wing surfaces were gently rinsed with ultrapure Milli-Q water to displace any loosely adhered particulates or surface contaminants without disrupting the native nanotopography.

The 5 mL cultures were washed twice and resuspended in sterile saline (0.9% NaCl) to a final volume of 1 mL. A single 1 mL bacterial suspension was added to each well, fully submerging the wing or control surface (glass coverslips) while avoiding the edge effects of a single droplet. Surfaces were incubated statically at room temperature for 2 h to allow sufficient time for bacterial attachment and colonisation. Non-adherent bacteria were removed by aspirating the suspension and gently rinsing with sterile saline.

### Live/dead fluorescence staining

Bacteria were stained with the propidium iodide (PI) component of the LIVE/DEAD BacLight bacterial viability kit (Thermo Fisher Scientific, USA, Cat. L7012), prepared per the manufacturer’s instructions. SYTO 9 from the kit was not used; the constitutive GFP of the strain provided the green (live) channel, chosen over SYTO 9 for better contrast in our setup. Stained samples were mounted in lidded circular micro-imaging chambers (Thermo Fisher Scientific) to limit water evaporation.

### Imaging setup and instrumentation

To map the spatiotemporal colonization dynamics and structural distribution of *E. coli* across the complex three-dimensional architecture of the nanostructured wing surfaces, high-resolution time-lapse microscopy was performed over a continuous 12-hour period. Imaging was conducted using a Digital Micromirror Device (DMD)-based CairnFocal Programmable Array Microscope platform (Cairn Research, UK) (14). Resolving bacterial interactions at a nanostructured interface introduces severe optical challenges, including localized background scattering and out-of-focus glare from the substrate topography. To overcome these limitations, the CairnFocal system was configured to exploit its virtual software-controlled pinhole arrays, optimizing the balance between high axial resolution and maximum signal-to-noise ratio.

Multi-position (XY) coordinates were mapped across the sample to ensure statistically representative sampling of the surface. At each position, optical sections (Z-stacks) were captured to reconstruct the true volumetric orientation of the bacteria relative to the surface nanotopography. Illumination intensity was carefully controlled to reduce phototoxic stress and fluorophore bleaching to preserve natural cellular viability across the extended timeframe. Multi-dimensional data sets (XYZ) were systematically acquired at synchronized intervals (0.5, 1, 2, 3, 4, 7, and 12 h post-inoculation), providing spatial mapping of the evolving bacterial-surface interface.

### Fluorescence imaging protocol

Live/dead staining was imaged using optical filters specific to GFP (ex/em 488/507 nm) and propidium iodide (ex/em 530/617 nm).

### Data acquisition and analysis

Multi-dimensional (XYZT) confocal and widefield imaging was performed on the CairnFocal Programmable Array Microscope platform using an optimized, automated acquisition routine. To preserve structural and temporal synchronization across multiple fields of view, acquisition followed a strict sequence: Time → Position → Slice → Channel.

Spatiotemporal dynamics were captured using one of two acquisition schemes: (1) a single continuous run on one sample section, with images acquired every 5 minutes, capturing green (live) and red (dead) channels simultaneously at each time point; or (2) several synchronized time points over an extended 12-hour period, using a fixed 30-minute sampling interval. At each XY position, optical sectioning was performed by acquiring a Z-stack of 121 continuous slices at a 0.5 *µ*m step size, yielding a total axial scan depth of 60 *µ*m. This volumetric profiling enabled 3D tracking of bacterial interactions at multiple depths across the complex topography of the *P. flavescens* wing surface.

Data were captured simultaneously across three optical channels: a green fluorescence channel, with high-power excitation optimized for live bacterial fluorophore expression (GFP); a red fluorescence channel, with high-power excitation optimized for the membrane-compromise indicator propidium iodide (PI); and a phase-contrast channel, providing transmitted-light phase imaging for stable surface contrast and a background topography reference.

Following acquisition, multi-dimensional image processing and spatial reconstruction were performed in Fiji (ImageJ). Positional datasets were processed sequentially along the X, Y, and Z axes to isolate single-cell coordinates and quantify fluorescent flux over time. A block diagram of this image processing pipeline, along with the fully annotated Python script used for automated batch analysis, is provided in the Supplementary Information (Sup. Note 3).

## Results and discussion

The results from the surface wettability measurements, SEM imaging, AFM analysis, and the Live/Dead fluorescence imaging assay provide a comprehensive understanding of the surface characteristics and bacterial interactions on *P. flavescens* wings. We review in detail the measurements we made on these wings in sequence. The high water contact angle (124° to 142°) measured on the forewings (Fig. 1a) confirms that the surface of *P. flavescens* wings is highly hydrophobic, a property that plays a key role in the insect’s ability to repel water and facilitate flight, by keeping the wings lightweight, by keeping the wings dry. The uniformity of these measurements across the wing suggests that the hydrophobic nature of the wing is consistent, which is important for maintaining functional properties.

**Fig. 1.**
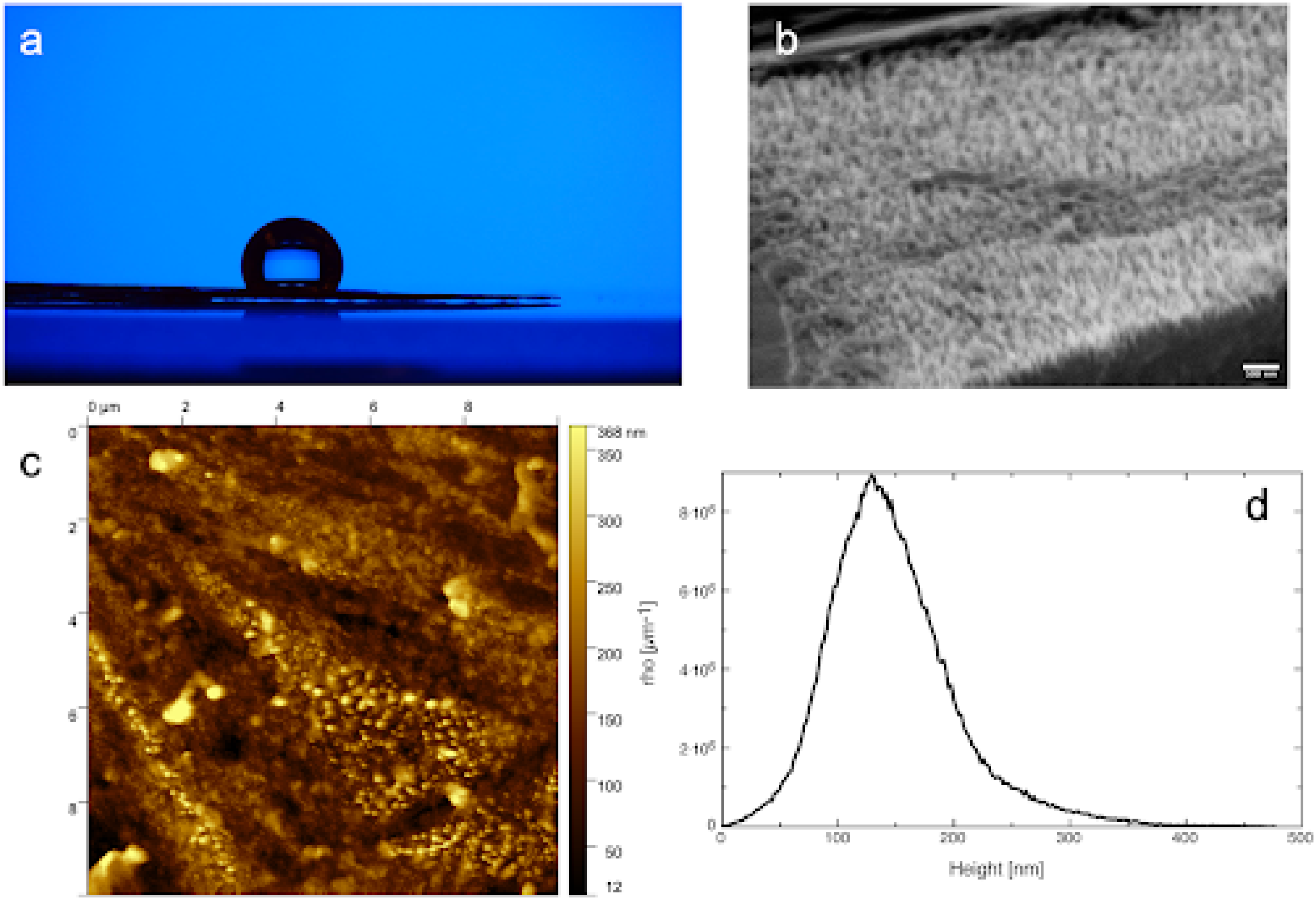
Surface wetting and nanotopographical characterization of *Pantala flavescens* wing surfaces. (a) Goniometer profile image showing a static water contact angle droplet on the dorsal surface of the wing, demonstrating its hydrophobic/superhydrophobic behavior. (b) Cross-sectional (side-view) scanning electron micrograph revealing the dense, highly ordered array of biopolymer nanopillars covering the wing cuticle (scale bar: 500 nm). (c) AFM 10 *×* 10 *µ*m topographical height map highlighting the spatial distribution and dense arrangement of the surface nanostructures. (d) Height distribution histogram extracted from the AFM topography shown in (c), with a peak nanopillar height centred at approximately 130 nm.

SEM images large areas and so samples the dominant nanostructural motifs representatively, whereas AFM resolves the true three-dimensional topography and the local mechanical contrast that lateral imaging cannot; using the two together, both revealed ridges, grooves, and irregular nanostructures on the wing surface, which are relatively consistent across different regions of the wing (Fig. 1b–d). Our measurements are comparable with Ishak *et al*. (15). In another study Wu *et al*. (16) showed that inhomogeneity of the surface nano-features increased the membrane strain at the apex of the wing feature, in comparison to the suspended region between neighbouring nanopillars. These nanostructural features are essential for enhancing mechanical properties, such as strength, flexibility, and hydrophobicity, as well as serving as microbial adhesion sites. The consistency in surface features across the wing surface ensures that the properties are consistent across the entire surface, i.e. self-cleaning via hydrophobicity and water beading as well as being anti-reflective.

ATR-FTIR spectroscopic profiling (Fig. 2) confirmed that the *P. flavescens* wing cuticle is composed of a dense, highly uniform macromolecular matrix of proteins, lipids, and chitin. Rather than acting as passive structural building blocks, these chemical components work synergistically with the surface nanotopography to dictate the wing’s physical and antibacterial behavior. The prominent Amide I (~1650 cm^−1^, C=O stretching) and Amide II (~1540 cm^−1^, N–H bending/C–N stretching) bands confirm a highly organized structural protein network. Together with the structural chitin exoskeleton, verified by the carbohydrate-specific stretching region at 1150 cm^−1^, this complex macromolecular matrix provides the essential mechanical compliance, strength, and aerodynamic flexibility required during flight.

**Fig. 2.**
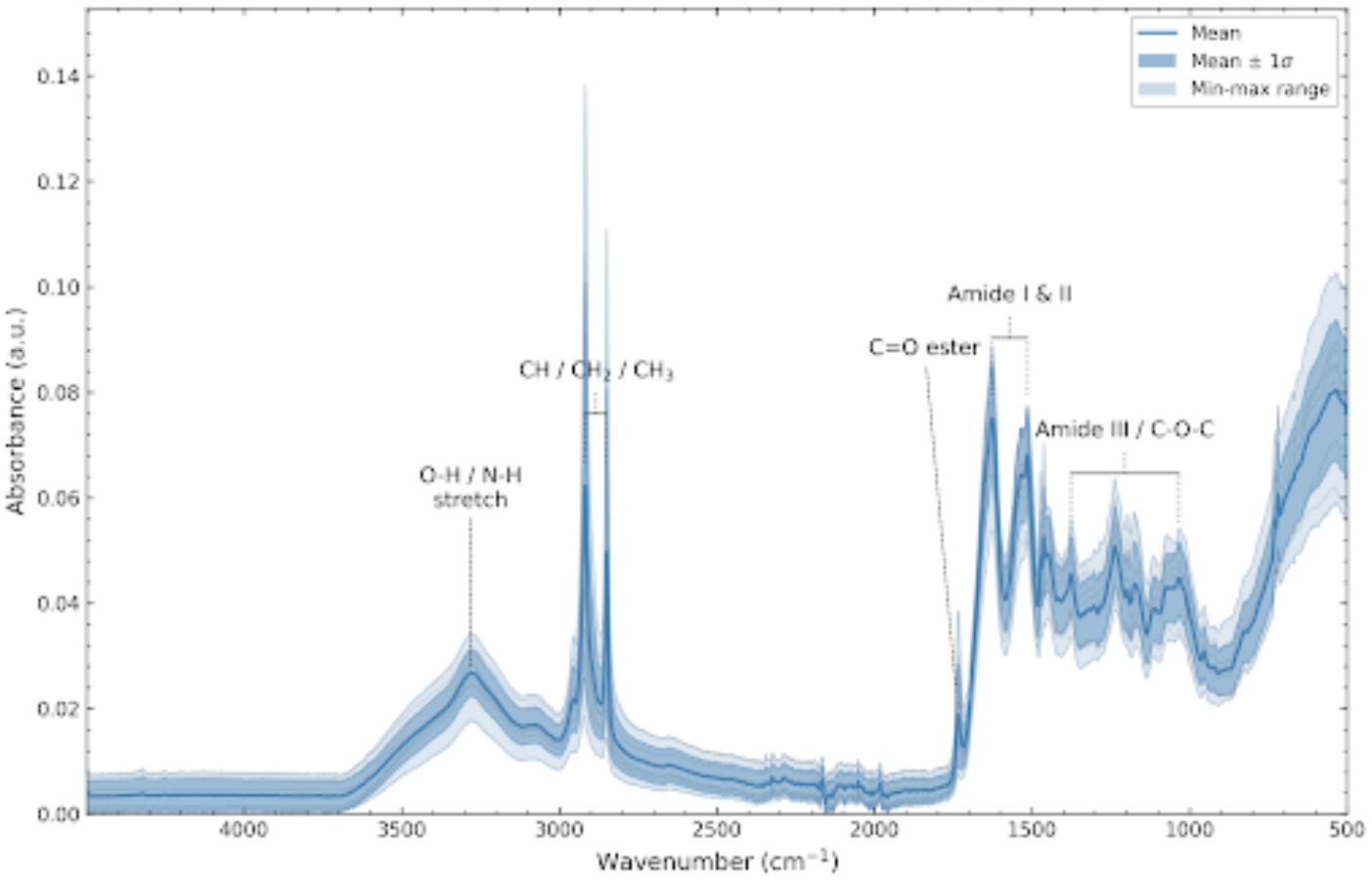
FTIR absorbance spectra of *P. flavescens* wing surfaces (*n* = 9 spectra, three each from the basal, middle, and apical regions). The mean spectrum (solid line) is shown with *±*1*σ* (dark shading) and full min–max range (light shading). Key absorption bands are assigned to O–H/N–H stretching (~3300 cm^−1^), aliphatic C–H stretching (~2920– 2850 cm^−1^), C=O ester (~1735 cm^−1^), Amide I and II (~1650 and 1540 cm^−1^, protein C=O and N–H), and Amide III/C–O–C stretching (~1380– 1030 cm^−1^, chitin). One-way ANOVA on baseline-corrected peak heights showed no significant difference between wing regions for any diagnostic band (aliphatic C–H, *p* = 0.69; Amide I, *p* = 0.27; chitin, *p* = 0.67; *F* (2, 6) in all cases), consistent with a uniform chemical composition across the wing surface.

Furthermore, the wing’s low surface energy and pronounced hydrophobicity are chemically reinforced by an outer epicuticular lipid layer, which is indicated by the strongly defined symmetric and asymmetric C–H stretching bands (~2920– 2850 cm^−1^) that isolate long-chain aliphatic hydrocarbons. This lipid-driven water repellency works alongside the nanotopography to achieve very high contact angles (124°– 142°), necessary for self-cleaning performance. Interestingly, initial bacterial colonization may be mediated by localized hydroxyl environments or bound water clusters, which are signaled by a broad, shallow O–H/N–H stretching envelope centred at ~3300 cm^−1^. These micro-environments may serve as transient chemical attachment sites that assist bacteria in attaching to the cuticle, where they are subsequently exposed to the wing surface of irregular nanopillars.

Comparative spectral profiling across the basal, middle and apical zones of the wing showed little to no variation in peak positions or relative intensities, indicating that surface chemical composition is homogeneous across the wing. Because the chemistry is uniform, regional differences in bacterial attachment or killing kinetics cannot be attributed to chemical gradients. This supports a bactericidal mechanism driven by the physical interaction of bacteria with the nanopatterned surface rather than by surface chemistry. The interpretation is consistent with earlier work: coating equivalent nanostructures with an inert layer such as gold does not diminish killing, indicating a mechanical origin (4), and membrane deformation on contact with the wing nanotopography, rather than a biochemical interaction, has been proposed as the damaging event.

An effective optical method to quantify bacterial viability on nanostructured surfaces relies on the LIVE/DEAD BacLight fluorescence assay, which utilises two nucleic acid stains: SYTO 9 and propidium iodide (PI). During the optimisation of this protocol it was discovered that GFP was a superior live stain, as it consistently showed a higher contrast to the background fluorescence than SYTO 9. For the purposes of this experiment, for live cells to fluoresce in only the green channel and dead cells to fluoresce in both the green and red channels, the swap from SYTO 9 to GFP was simple and had no other effects. PI is membrane-impermeable and exclusively enters bacterial cells with structurally compromised membranes, binding to DNA and RNA to emit a red fluorescence signal. When used together, these fluorophores allow for clear differentiation between live cells with intact envelopes and dead, membrane-compromised bacteria (17). The stained bacterial populations are subsequently visualized using widefield epifluorescence imaging, where the spatial distribution and relative intensities of the green and red fluorescence signals offer a direct, quantitative measure of the substrate’s contact-based killing efficiency.

Widefield epifluorescence is exceptionally well-suited for evaluating antimicrobial substrates because it facilitates the direct, *in situ* characterization of bacteria without disrupting the delicate cell-surface interface. This non-destructive observation preserves the native spatial relationship between the bacterial envelope and the underlying topography, ensuring that the detected bactericidal phenomena stem from direct contact rather than preparation-induced artifacts. When coupled with LIVE/DEAD fluorophores, it provides an invaluable framework for studying biomimetic surfaces by directly correlating localized membrane disruption with defined spatial regions. Widefield epifluorescence was chosen over confocal to reduce phototoxicity, as confocal provided little extra information.

The Live/Dead bacterial viability assay provided compelling evidence of the antimicrobial properties of *P. flavescens* wings. The increase in dead bacteria (red fluorescence) over time shows that the wing surface actively kills bacteria when compared to a control sample. Over this time series there is a gradual increase in bacterial death, particularly after 2 hours; because the wing was imaged inverted, this terminal killing time reflects how long *E. coli* take to reach and attach to the surface, which cannot occur by sedimentation. The combination of high-resolution fluorescence imaging and multi-dimensional acquisition provided valuable insights into bacterial adherence and mortality on the wing surfaces, with the 4-hour time point showing a peak in bacterial death.

Time-resolved *in situ* imaging captures a graded transition in single-cell fluorescence on the wing surface (Fig. 3). Green GFP signal rises early from a substantial non-zero baseline (frame 0 at *t* = 0 min) to a transient peak (~2.5-fold above baseline at frame 1; *n* = 100 cells), then declines inversely as the red propidium iodide (PI) signal rises, with PI uptake across the population peaking between frames 3 and 6 (*t* = 15–30 min).

**Fig. 3.**
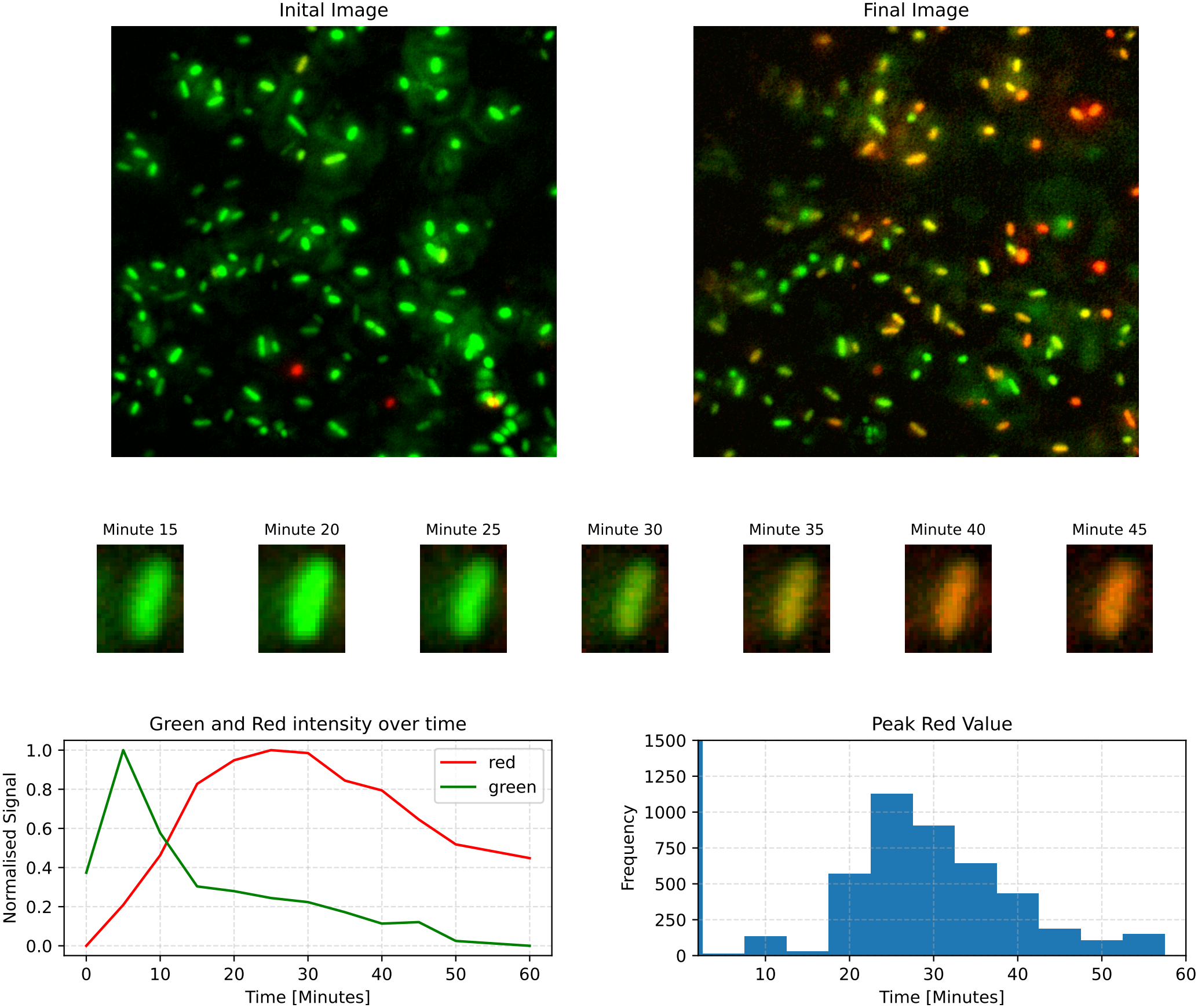
Time-resolved *in situ* fluorescence monitoring of *Escherichia coli* viability on *Pantala flavescens* wing surfaces. Top panels display epifluorescence micrographs capturing the global transition from a highly viable population at initial exposure (Initial Image, dominated by green GFP fluorescence) to a structurally compromised population following extended incubation (Final Image, showing widespread red propidium iodide fluorescence). The middle panel sequence tracks an individual bacterial cell through successive image frames (Time 15 to 45 minutes), highlighting the localized, real-time progression of membrane lysis marked by a green-to-red fluorophore transition. The bottom left panel plots the normalized green and red fluorescent signal intensities as a function of frame number, showing a distinct green signal collapse matching a reciprocal surge in red intensity. The bottom right histogram charts the frequency distribution of the frame at which the red signal peaks, demonstrating that the onset of cell death peaks between 15 and 35 minutes. Frames are collected at 5 min intervals.

**Fig. 4.**
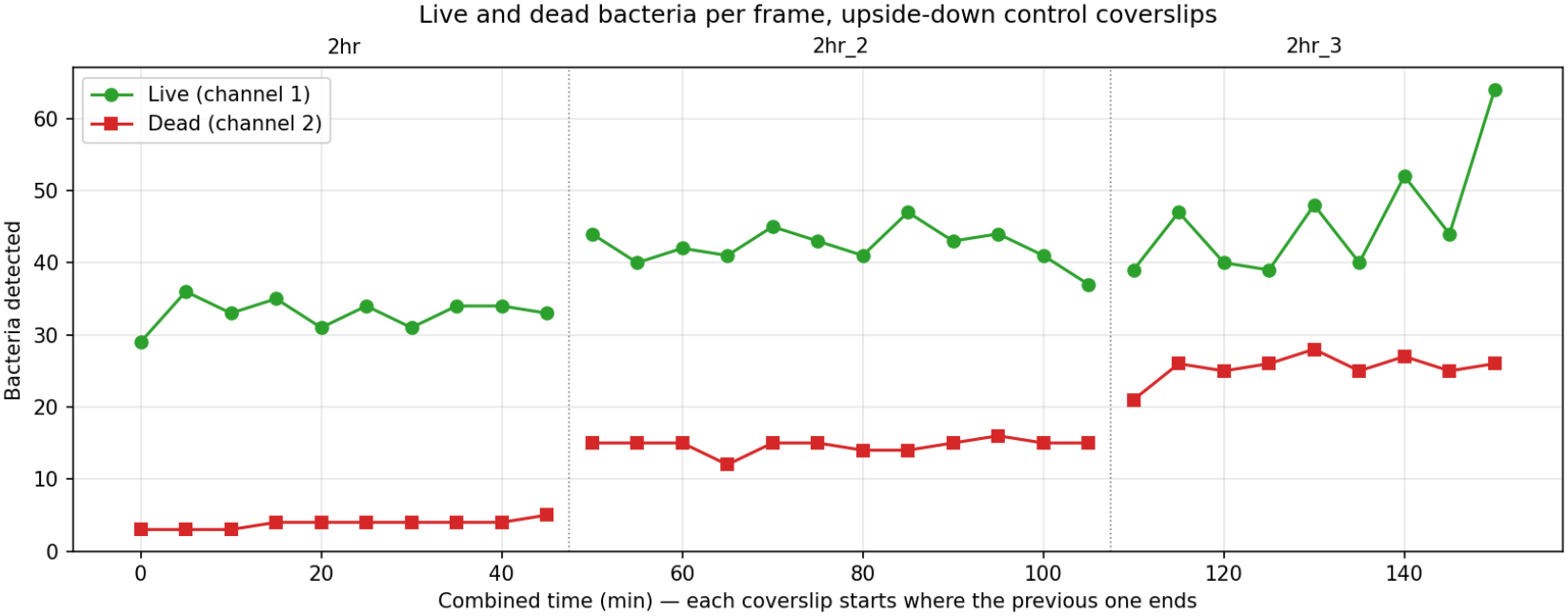
Control sample. Glass cover slip. Number of live (green, channel 1) and dead (red, channel 2) bacteria detected per frame over time.

**Fig. 5.**
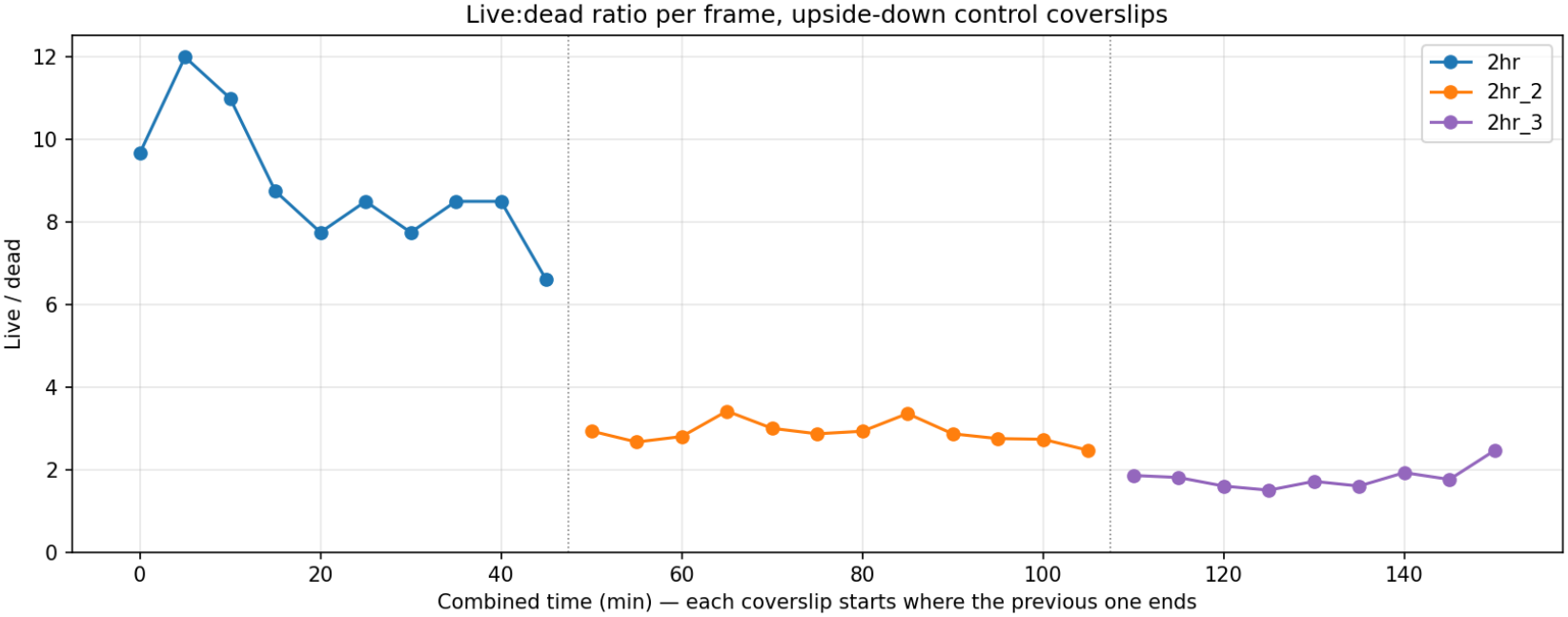
Control sample. Glass cover slip. Ratio of live to dead cells over time.

**Fig. 6.**
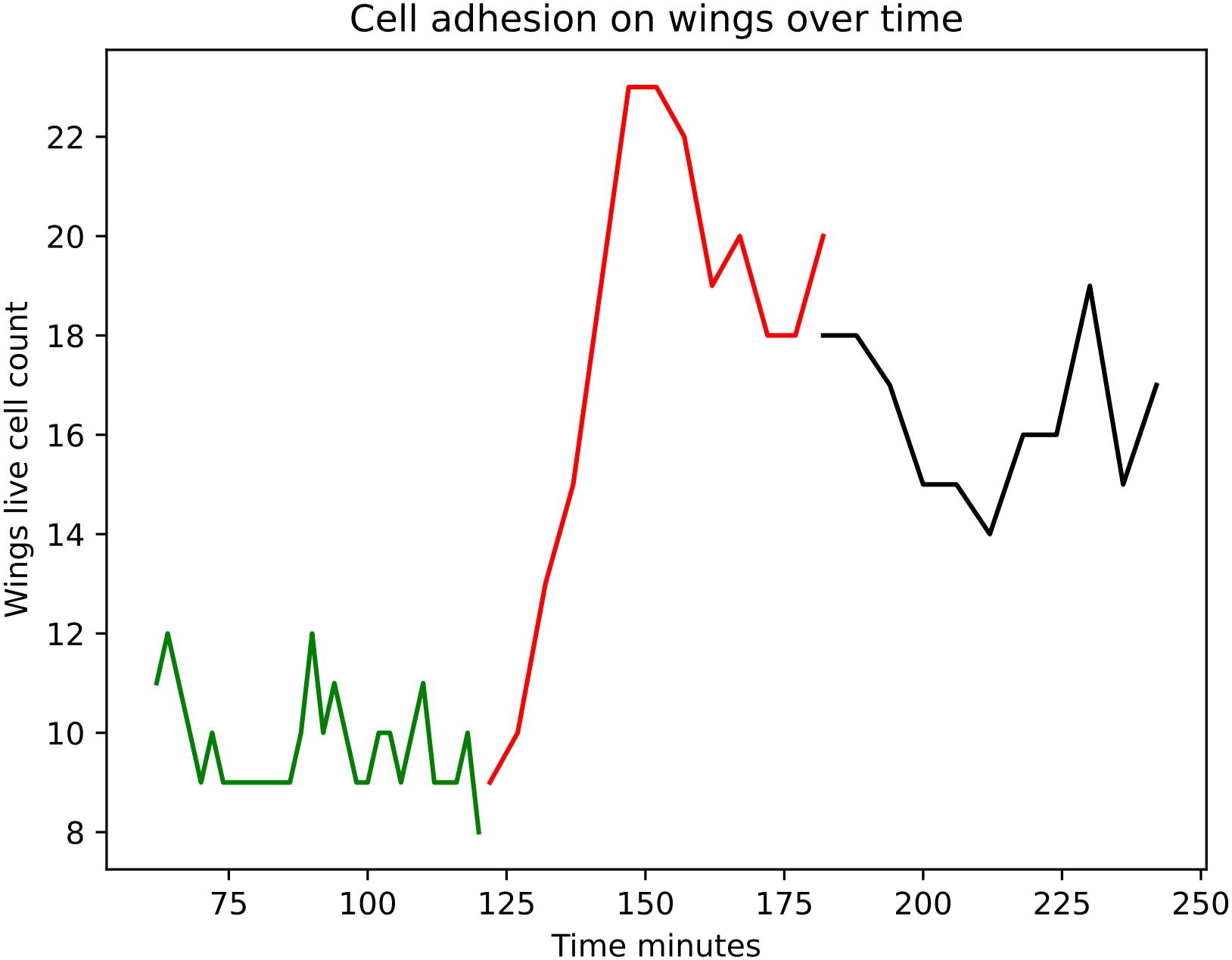
Number of cells adhered to the surface of a wing over time. Green second hour, red third hour, black fourth hour.

**Fig. 7.**
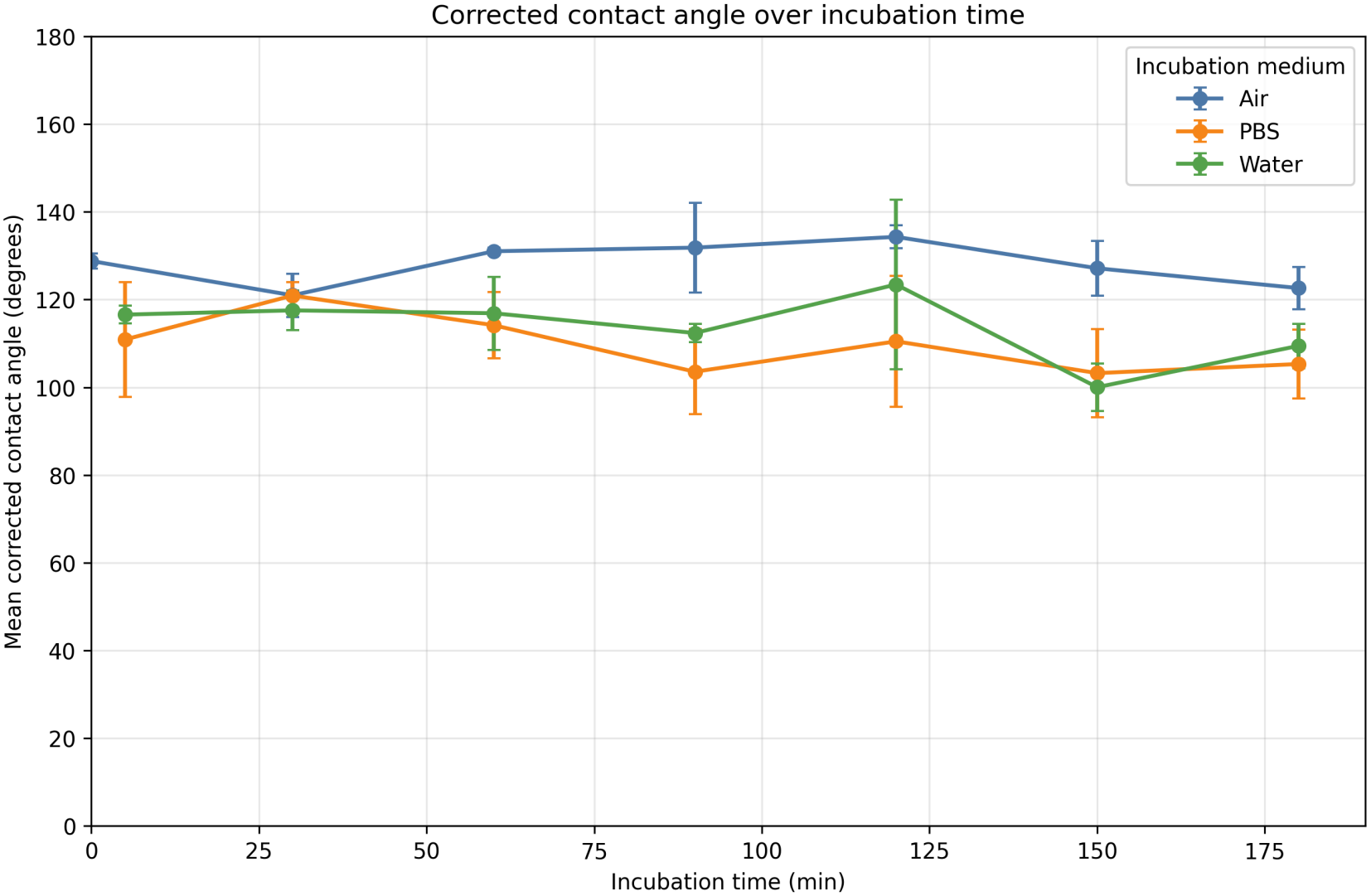
The water contact angle measured using a contact angle goniometer. There is little change over time for samples, in PBS and in water. However, there is difference (~10°) between samples stored in liquid and those stored in air.

This particular strain carries a single-copy, chromosomally integrated constitutive GFP at the lambda attachment site (*attB*)

### Strain

*Escherichia coli* K-12 MG1655 [pUA66-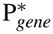 - *gfpmut2*]

### Host Genotype

F^−^ *λ*^−^ *ilvG*^−^ *rfb-50 rph-1*

### Plasmid

pUA66 (pSC101 *ori*, Kan^R^, 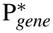 -*gfpmut2*)

Because expression is constitutive and independent of any stress promoter, cell-associated fluorescence reflects the amount and photophysical state of a constant fixed GFP pool rather than the activity of a specific regulon. The strain therefore acts as its own promoter-independent control: any change in green signal on the timescale of the killing event must arise from a change to the GFP already present in the cell, not from any induced transcription. Consistent with this, the green signal does not appear from nothing but rises from an appreciable resting level (Fig. 3, bottom left), as expected for a constitutively labelled population.

We interpret the early green fluorescence transient as a biophysical change in this existing GFP pool as the cell envelope begins to fail or become damaged, rather than as a transcriptional stress response. GFP fluorescence emission is highly sensitive to its local environment through pH, self-quenching and effective concentration, so membrane perturbation and the accompanying loss of the proton motive force can raise per-molecule brightness or apparent concentration with no change in the actual GFP amount. The assay conditions reinforce this reading: the *E. coli* cells are held in unbuffered 0.9% saline at room temperature, a non-nutritive, poorly buffered medium in which local pH shifts readily on loss of membrane integrity and in which sustained transcription and translation are unlikely. The precise origin of the transient, whether a pH shift, relief of self-quenching, or a change in cell volume, is not resolved by our data. Comparable artefacts are documented for SYTO 9: dead Gram-negative cells can stain more brightly than live ones (18), and because SYTO 9 is partly a substrate of multidrug efflux pumps, its retention depends on efflux activity, so a cell’s SYTO 9 signal can change as that activity fails (19). A genetically encoded reporter is not an efflux substrate, so the effect here cannot be efflux-mediated.

The order in which the two markers appear follows directly from graded, progressive permeabilisation of the envelope. Early, initially size-selective defects permit equilibration of small ions, and the accompanying photophysical change of the trapped GFP pool, while still excluding PI (668 Da). The dye enters only once the lesions enlarge sufficiently, driving the red rise that peaks between frames 5 and 7. The inverse decay of the green signal over the same interval is consistent with dilution and loss of cytoplasmic GFP (27 kDa) through these enlarging breaches. Green thus precedes red as a consequence of pore-size progression rather than any programmed cellular response.

Read this way, the data resolve a distinct intermediate state that precedes lysis and show that killing on the nanostructured surface proceeds not as instantaneous macro-scale rupture but as a staggered, escalating failure of the cell envelope. At five minutes per frame, the full green-to-red transition (single-cell montage frames 3 to 9; population red peak frames 5 to 7) corresponds to a graded process over approximately 15 to 30 minutes.

Under identical imaging, the flat control coverslip shows slower kinetics. Because the same illumination protocol applies to both surfaces, this control also distinguishes genuine leakage-driven green decline from photobleaching. Due to the optical properties of the wing, the wing and the control cover slip were mounted upside down and imaged from below, for the wing bacterial adhesion only occurred in the second hour after inoculation. To investigate this, the contact angle of the wing was measured over time, supplementary material fig 7, there is no indication that there is a change in contact angle over time leading to the sudden adhesion event observed after 2 hours.

The single-cell kinetics constrain, but do not settle, the killing mechanism. A single puncture large enough to admit PI would be expected to produce near-simultaneous loss of GFP and entry of PI; instead, envelope failure on the wing proceeds through small, initially size-selective defects that enlarge over 15 to 30 minutes. This is more consistent with sustained strain imposed by the nanopillars than with direct penetration. Electron tomography of fixed *E. coli* on synthetic wing-mimetic nanopillars likewise found envelope deformation and occasional penetration without lysis (10), but as post-fixation snapshots such data cannot show how envelope failure progresses, which is what live single-cell imaging adds here. Our data cannot distinguish between the candidate sources of that strain: stretching of the envelope over pillar apices (16), adhesion-driven deformation and tearing as cells move on the surface (8), or a contribution from oxidative stress, as reported on the same synthetic surfaces (10). Three experiments would discriminate between them. Probes of graded molecular size, such as SYTOX dyes or fluorescent dextrans, would track how pore size grows with time; a membrane-potential reporter such as DiSC_3_(5) would test directly whether depolarisation precedes PI entry, as our interpretation of the GFP transient requires; and comparing *E. coli* with a Gram-positive species, or using synthetic surfaces of controlled pillar spacing, would show which mechanism dominates. Finally, because the wing was imaged inverted, cells could not reach it by sedimentation; the delay before they adhere suggests that, at the population level, killing is limited by when cells reach and attach to the surface rather than by how quickly they die once attached.

## Conclusions

Combining contact angle goniometry, SEM, AFM, and ATR-FTIR, we characterised the dorsal surface of the *P. flavescens* wing as a dense array of biopolymer nanopillars approximately 130 nm in height (AFM) with lateral spacing on the order of 250 nm (SEM), overlying a uniform chitin, protein, and lipid cuticle. The surface is strongly hydrophobic, with static water contact angles of 124° to 142°, and both the wetting behaviour and the chemical composition are homogeneous across the basal, middle, and apical zones. The absence of any significant regional variation in the diagnostic FTIR bands (one-way ANOVA, *p* = 0.69, 0.27, and 0.67 for aliphatic C–H, Amide I, and chitin respectively) is informative rather than merely confirmatory: because the surface chemistry does not vary across the wing, spatial differences in bacterial fate cannot be attributed to chemical gradients. Taken with the established finding that coating equivalent nanostructures in inert gold does not diminish killing, this points to a topographic rather than a chemical origin for the bactericidal action.

Using constitutive-GFP-labelled *E. coli* with propidium iodide and time-resolved *in situ* fluorescence imaging, we tracked the fate of individual bacterial cells on the wing surface. The key observation is that killing does not occur as an instantaneous mechanical rupture but as a graded, escalating failure of the cell envelope that passes through a resolvable intermediate state. Each cell exhibits an early rise in green fluorescence followed by its inverse decay as the red PI signal appears, a sequence consistent with progressive permeabilisation: early size-selective defects permit equilibration of small ions and perturb the trapped GFP pool while still excluding PI (668 Da), and only once the lesions enlarge does PI enter and cytoplasmic GFP (27 kDa) leak out. The full per-cell transition spans approximately 15 to 30 minutes once contact is engaged. This per-cell timescale should be distinguished from the slower population-level onset of death observed over several hours, which reflects the time required for cells to reach and attach to the inverted surface rather than the speed of the killing event itself. On the control surface, there is a gradual linear increase in the PI signal (dead) over a three-hour imaging period. However, on the wing surface there is a rapid increase in the number of dead bacteria, indicated by an increase in the PI signal but also counted for individual bacteria which peaks 30 minutes (N cells > 130) after the adhesion event. These kinetics are more consistent with progressive, strain-driven growth of envelope defects than with single puncture events, although the source of that strain remains open (see Results and discussion).

A methodological consequence follows from the use of a single-copy, chromosomally integrated constitutive GFP. Because expression is independent of any stress promoter, the early green transient must arise from a biophysical change to the GFP that is already present in the bacterial cell, most plausibly a pH shift, relief of self-quenching, or a volume change accompanying loss of the proton motive force, rather than from an induced stress response. The strain therefore acts as its own promoter-independent reporter of envelope failure, and this readout is not limited to dragonfly-wing substrates.

Practically, the finding that killing is topographic and independent of the cuticle chemistry means a synthetic mimic need only reproduce the surface geometry, its pillar height, spacing, and aspect ratio, and not the underlying material chemistry. The resolvable sub-lytic intermediate also offers a design target, in that features which maximise sustained envelope strain should drive cells past this threshold more reliably. We note that our proposed dependence of terminal killing time on how quickly cells reach and attach to the inverted wing is inferred rather than directly measured here, and that firm comparative kill rates await the control quantification above. Systematic variation of nanofeature dimensions against bacterial form factor remains the outstanding step toward rational design of contact-killing surfaces.

## ACKNOWLEDGEMENTS

S.S. gratefully acknowledges the Higher Education Commission (HEC) of Pakistan for a six-month research fellowship under the International Research Support Initiative Program (IRSIP, PIN 72196), which supported his research visit to the University of Sheffield. We acknowledge funding for Mr Conrad Mcdonnell from an EPSRC doctoral landscape award. We thank Dr Eleanor Harrison (University of Sheffield) for providing the *E. coli* MG1655-GFP strain.

## Supplementary Note 1: Control

The wing data was collected on *Pantala flavescens* dragonfly wings mounted upside down and imaged from below. These samples showed little adherence of bacterial cells for the first two hours, with an increase in bacterial adherence occurring in the third hour. To allow a direct comparison between a cover slip control and a wing, a cover slip was mounted above the sample reservoir replicating the conditions used when imaging the wing. The data given in supplementary figure 1, show a gradual increase in the number of bacteria adhering to the cover slip. Three cover slips were used, each one imaged for one hour before being replaced with the next. This photo-toxicity ratio is stable over the second and third hours, Figure supplementary 2.

## Supplementary Note 2: Cell adhesion times

Due to the irregular surface topography and strong light scattering of the wings, direct transmission imaging was unfeasible, necessitating an inverted mounting configuration. In contrast to the linear kinetics seen on the glass coverslip, bacterial adhesion on the wing exhibited a non-linear profile that reached a maximum at two hours and 30 minutes.

## Supplementary Note 3: Image processing pipeline

### Load Data-TIFF

An image file is read in to python as an array of time × channel × Z slice × height × width. The frames are placed using Micro-Manager’s own index.

### Processing each channel

live (channel 1, and dead (channel 2).

### Clean each plane

- First we apply a 3×3 median filter to remove hot pixels
- transforms the image so the noise level is even, then denoises it with non-local means
- transforms it back
- subtracts a smooth background, made with a 51-pixel median filter on a 4× smaller copy of the image followed by a Gaussian blur.

### Sum Z planes

adds the 7 cleaned slices together to give one image per time point.

### Shared threshold

One threshold value is used per channel. It is calculated from all frames together as background + (a small constant × noise).

### Segment and filter

- marks pixels above the threshold
- removes 1-pixel specks and fills holes
- labels each connected object
- throws away objects touching the image edge
- keeps objects of 12–3,000 pixels with a length-to-width ratio of 8 or less.
- The number of objects in each frame is kept in a counts table.

### Live ÷ dead ratio

the two channels’ counts are divided frame by frame.

## Bibliography

1. P. B. Clapham and M. C. Hutley. Reduction of lens reflexion by the “moth eye” principle. Nature, 244:281–282, 1973. doi: 10.1038/244281a0.

2. Mikhail Kryuchkov, Oleksii Bilousov, Jannis Lehmann, Manfred Fiebig, and Vladimir L. Katanaev. Reverse and forward engineering of Drosophila corneal nanocoatings. Nature, 585(7825):383–389, 2020. doi: 10.1038/s41586-020-2707-9.

3. Bharat Bhushan. Biomimetics: lessons from nature, an overview. Philosophical Transactions of the Royal Society A, 367(1893):1445–1486, 2009. doi: 10.1098/rsta.2009.0011.

4. Elena P. Ivanova, Jafar Hasan, Hayden K. Webb, Vi Khanh Truong, Gregory S. Watson, Jolanta A. Watson, Vladimir A. Baulin, Sergey Pogodin, James Y. Wang, Mark J. Tobin, Christian Löbbe, and Russell J. Crawford. Natural bactericidal surfaces: mechanical rupture of Pseudomonas aeruginosa cells by cicada wings. Small, 8(16):2489–2494, 2012. doi: 10.1002/smll.201200528.

5. Jafar Hasan, Hayden K. Webb, Vi Khanh Truong, Sergey Pogodin, Vladimir A. Baulin, Gregory S. Watson, Jolanta A. Watson, Russell J. Crawford, and Elena P. Ivanova. Selective bactericidal activity of nanopatterned superhydrophobic cicada Psaltoda claripennis wing surfaces. Applied Microbiology and Biotechnology, 97(20):9257–9262, 2013.

6. Thomas E. Catley, Rebecca M. Corrigan, and Andrew J. Parnell. Designing effective antimicrobial nanostructured surfaces: highlighting the lack of consensus in the literature. ACS Omega, 8(17):14873–14883, 2023. doi: 10.1021/acsomega.2c08068.

7. Jessica Román-Kustas, Jacob B. Hoffman, Julian H. Reed, Andrew E. Gonsalves, Junho Oh, Longnan Li, Sungmin Hong, Kyoo D. Jo, Catherine E. Dana, Nenad Miljkovic, Donald M. Cropek, and Marianne Alleyne. Molecular and topographical organization: influence on cicada wing wettability and bactericidal properties. Advanced Materials Interfaces, 7(10): 2000112, 2020. doi: 10.1002/admi.202000112.

8. Chaturanga D. Bandara, Sanjleena Singh, Isaac O. Afara, Annalena Wolff, Tuquabo Tesfamichael, Kostya Ostrikov, and Adekunle Oloyede. Bactericidal effects of natural nanotopography of dragonfly wing on Escherichia coli. ACS Applied Materials & Interfaces, 9(8): 6746–6760, 2017. doi: 10.1021/acsami.6b13666.

9. Denver P. Linklater, Huu Khuong Duy Nguyen, Chris M. Bhadra, Saulius Juodkazis, and Elena P. Ivanova. Influence of nanoscale topology on bactericidal efficiency of black silicon surfaces. Nanotechnology, 28(24):245301, 2017. doi: 10.1088/1361-6528/aa700e.

10. J. Jenkins, J. Mantell, C. Neal, A. Gholinia, P. Verkade, A. H. Nobbs, and B. Su. Antibacterial effects of nanopillar surfaces are mediated by cell impedance, penetration and induction of oxidative stress. Nature Communications, 11:1626, 2020. doi: 10.1038/s41467-020-15471-x.

11. Ahmed Zia. Biosystematics of damselflies (Zygoptera: Odonata) of Pakistan. PhD thesis, Department of Entomology, Pir Mehr Ali Shah Arid Agriculture University, Rawalpindi, Pakistan, 2010.

12. Muhammad Tariq Chaudhry. Systematics of dragonflies (Anisoptera: Odonata) of Pakistan. PhD thesis, Department of Entomology, Pir Mehr Ali Shah Arid Agriculture University, Rawalpindi, Pakistan, 2010.

13. F. C. Fraser. The Fauna of British India, including Ceylon and Burma. Odonata, Vols. I–III. Taylor and Francis, London, 1933–1936.

14. Liyana Valiya Peedikakkal, Andrew Furley, and Ashley J. Cadby. A multimodal adaptive super-resolution and confocal microscope. bioRxiv 397273, 2018.

15. Mohd I. Ishak, Joshua Jenkins, Satishkumar Kulkarni, Thomas F. Keller, Wuge H. Briscoe, Angela H. Nobbs, and Bo Su. Insights into complex nanopillar-bacteria interactions: roles of nanotopography and bacterial surface proteins. Journal of Colloid and Interface Science, 604:91–103, 2021. doi: 10.1016/j.jcis.2021.06.173.

16. Songmei Wu, Flavia Zuber, Katharina Maniura-Weber, Juergen Brugger, and Qun Ren. Nanostructured surface topographies have an effect on bactericidal activity. Journal of Nanobiotechnology, 16:20, 2018. doi: 10.1186/s12951-018-0347-0.

17. L. Boulos, M. Prévost, B. Barbeau, J. Coallier, and R. Desjardins. LIVE/DEAD BacLight: application of a new rapid staining method for direct enumeration of viable and total bacteria in drinking water. Journal of Microbiological Methods, 37(1):77–86, 1999. doi: 10.1016/S0167-7012(99)00048-2.

18. Philipp Stiefel, Sabrina Schmidt-Emrich, Katharina Maniura-Weber, and Qun Ren. Critical aspects of using bacterial cell viability assays with the fluorophores SYTO9 and propidium iodide. BMC Microbiology, 15:36, 2015. doi: 10.1186/s12866-015-0376-x.

19. Gabriel Antonio Salvador Minero, Peter Bundgaard Larsen, Marie Eline Hoppe, and Rikke Louise Meyer. Bacterial efflux pumps excrete SYTO^TM^ dyes and lead to false-negative staining results. Analyst, 149:2232–2235, 2024. doi: 10.1039/D3AN02112B.

